# From mouse to human: dual geometric mapping of cells and genes in cross-species single-cell transcriptomes

**DOI:** 10.64898/2026.12.02.770729

**Authors:** Kentaro Nishi, Yasushi Okochi, Shunta Sakaguchi, Yuichiro Yada, Honda Naoki

**Affiliations:** Laboratory for Data-driven Biology, Graduate School of Integrated Sciences for Life, Hiroshima University, Higashihiroshima, Hiroshima, Japan; Laboratory for Data-driven Biology, Nagoya University Graduate School of Medicine, Nagoya, Japan; Center for One Medicine Innovative Translational Research (COMIT), Nagoya University, Nagoya, Japan

## Abstract

Even corresponding mouse and human cell types can differ in gene expression, while orthologous genes may be expressed in different cell populations. Thus, cell-type labels and gene orthology alone may not fully capture conserved and species-specific gene-expression patterns. Here, we introduce SpecLink, which independently infers cell-to-cell and gene-to-gene correspondences using fused Gromov–Wasserstein optimal transport. Without fixing ortholog matches, SpecLink compares within-species geometry and comparable statistical features. We applied SpecLink to mouse and human liver data, examining hepatocyte zonation, a spatial gene-expression gradient. SpecLink linked hepatocytes with similar zonation states and genes with similar expression patterns, including pairs outside predefined ortholog matches. By combining inferred maps, SpecLink enabled “computational humanization” of mouse transcriptomes, transforming mouse gene-expression data into human cell and gene coordinates. We demonstrated SpecLink’s applicability across multiple cell types. These findings suggest that cell and gene correspondences provide a basis for translating gene-expression patterns across species, beyond ortholog-based mapping.

## Introduction

Translating findings from mouse models to human biology requires understanding which gene-expression patterns are shared across species and which are species-specific. Conventional comparisons often rely on gene orthology and cell-type annotations to identify corresponding genes and cell populations [1, 2]. However, these relationships do not necessarily reflect similarities in gene expression across species [3, 4], potentially limiting the translation of findings from mice to humans.

At the gene level, orthologous genes provide a natural basis for cross-species comparison because they descend from a common ancestral gene through speciation [5]. However, orthologous genes may exhibit different expression patterns across cell types and cellular states between species, potentially leading to differences in their biological roles [3, 6]. Such differences have important implications for translating findings from mouse models to humans. For example, genes encoding potential therapeutic targets have been shown to exhibit species-specific expression patterns across sensory neuron populations [7]. Consequently, even when a therapeutic target is evolutionarily conserved, differences in the cell populations expressing that target may affect the translation of therapeutic findings from mice to humans. Thus, orthology does not necessarily imply correspondence in transcriptomic behavior, motivating the inference of gene-to-gene relationships that capture similarities in expression patterns [4].

At the cellular level, corresponding cell types in mice and humans can exhibit substantial differences in gene-expression profiles [3]. Furthermore, cell-type annotations are not necessarily standardized across datasets and species, making it difficult to identify corresponding cell populations based on their labels alone [8]. Thus, cell-to-cell correspondence across species cannot necessarily be determined from cell-type annotations alone.

Large-scale single-cell RNA-seq data [9, 10] provide a way to address these two correspondence problems within the same framework. When focusing on cells, we examine which genes are expressed in each cell and their expression levels. When focusing on genes, we examine which cells express each gene and its expression levels across those cells. Thus, the same data can be used to investigate both cell-to-cell and gene-to-gene relationships.

Based on this dual representation, we hypothesized that the relational structure of single-cell transcriptomes is conserved across species along both the cell and gene dimensions. Specifically, although mouse and human cells may differ in their gene-expression profiles, the overall arrangement of cells in gene-expression space may be similar between species, preserving the geometric patterns of pairwise distances among cells. Likewise, genes may exhibit similar arrangements based on their expression across cells. These structural similarities could allow us to infer cell-to-cell and gene-to-gene correspondences across species without relying on predefined matches [11, 12]. The inferred correspondences can then be combined to reconstruct gene expression in the cells and genes of the target species.

Here, we introduce SpecLink, a computational framework based on fused Gromov–Wasserstein optimal transport (FGW) [13] that independently infers cell-to-cell and gene-to-gene correspondences across species. SpecLink combines within-species pairwise distance structures with statistical features comparable across species to estimate probabilistic cell and gene maps, without imposing predefined ortholog matches. By combining these maps, SpecLink enables gene-expression data to be transformed between species. In this study, we demonstrate this transformation from mouse to human by mapping mouse gene expression into human cell and gene coordinates, a process we call computational humanization of mouse transcriptomes.

We applied SpecLink to mouse and human liver single-cell atlases, focusing on hepatocyte zonation, a well-characterized pattern of spatial variation in gene expression within the hepatic lobule. The inferred cell map linked hepatocytes with similar zonation states, while the gene map preferentially linked genes with similar zonation trends and recovered a subset of known ortholog pairs. Combining these maps produced humanized expression profiles that captured broad human zonation patterns. We further applied SpecLink to liver datasets containing multiple cell types. Together, these findings suggest that cell and gene correspondences can provide a basis for translating transcriptomic information from mice to humans.

## Results

### SpecLink: A framework for linking across different species

SpecLink is a computational framework for linking cells and genes across species using single-cell transcriptomic data. Unlike approaches based on one-to-one orthology, SpecLink infers these correspondences from gene-expression patterns. The same expression matrix provides two perspectives: cells characterized by their expression across genes and genes characterized by their expression across cells (Fig. 1A).

**Figure 1:**
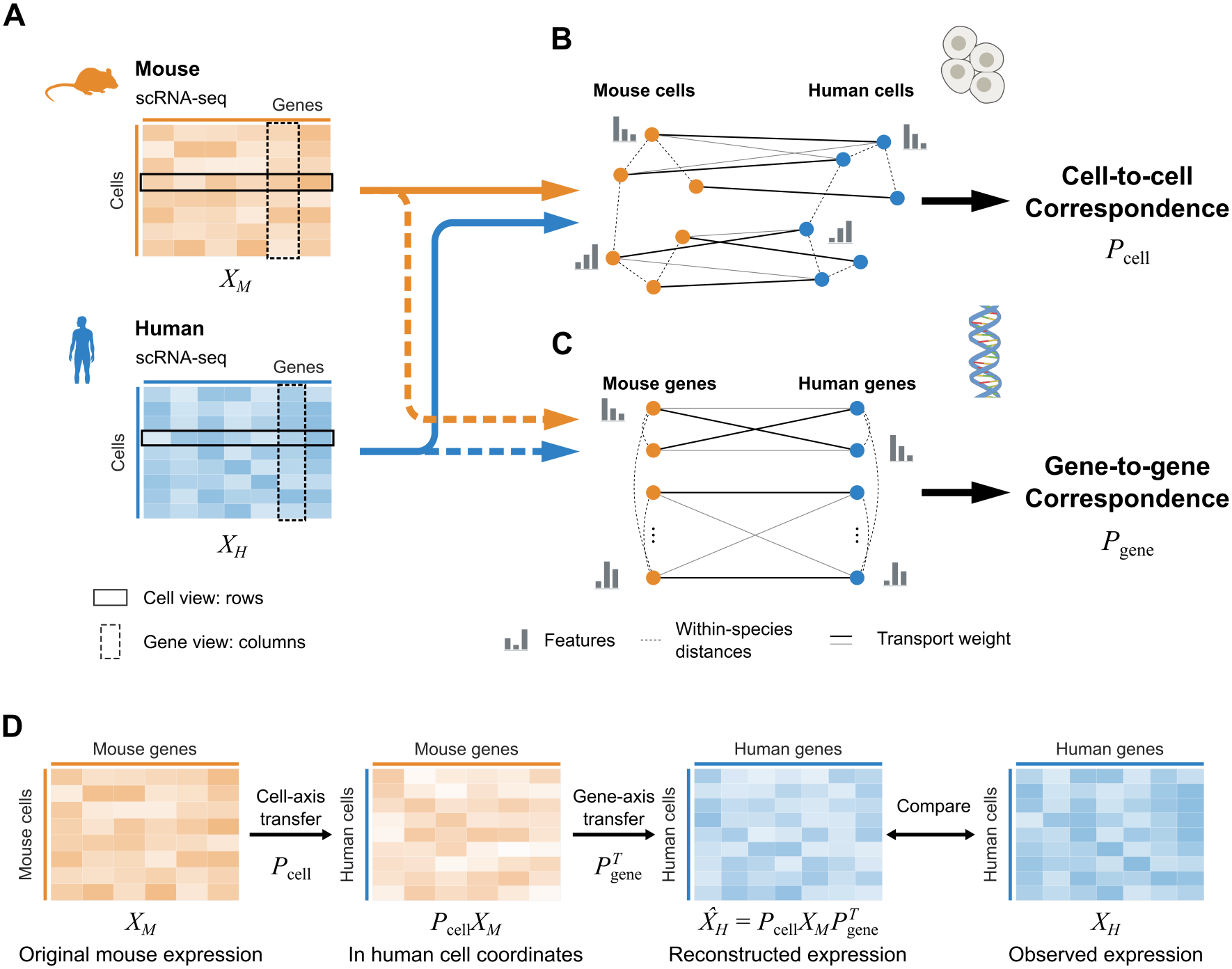
Schematic overview of SpecLink. SpecLink links mouse and human single-cell RNA-sequencing (scRNA-seq) data by separately estimating cell-to-cell and gene-to-gene correspondences using fused Gromov–Wasserstein optimal transport (FGW). FGW combines within-species distance structures with cross-species feature costs. (A) Input expression matrices. Mouse and human scRNA-seq data are represented by expression matrices *X*_*M*_ and *X*_*H*_, respectively, with cells in rows and genes in columns. Solid outlines highlight cell profiles (rows), whereas dashed outlines highlight gene profiles (columns). The same expression data therefore provide cell-level and gene-level views for correspondence estimation. (B) Cell-to-cell matching. FGW uses within-species cell-to-cell distances and cross-species feature costs to estimate a weighted transport map between mouse and human cells. Line widths indicate transport weights. (C) Gene-to-gene matching. FGW similarly uses within-species gene-to-gene distances and cross-species feature costs to estimate a weighted transport map between mouse and human genes. Gene correspondences are inferred without fixing predefined ortholog pairs. Line widths indicate transport weights. (D) Reconstruction in human cell and gene coordinates. The cell map first transfers mouse gene-expression data to human cell coordinates, yielding expression profiles of mouse genes across human cells. The gene map then transfers these profiles to human gene coordinates. The resulting reconstruction can be compared with observed human expression to assess agreement in expression patterns.

SpecLink uses fused Gromov–Wasserstein optimal transport (FGW) [13] to estimate cell and gene correspondences independently (Fig. 1B, C). FGW combines two cost terms: a distance-based term and a feature-based term. The distance-based term favors correspondences that preserve similarities in pairwise distance structures across species, whereas the feature-based term favors cells or genes with similar statistical features. For cell-to-cell linking, FGW uses cell-to-cell distances and cell-level features (Fig. 1B). For gene-to-gene linking, it similarly uses gene-to-gene distances and gene-level features (Fig. 1C). These analyses yield two transport maps representing cell-to-cell and gene-to-gene correspondences across species, respectively.

SpecLink can also combine the cell and gene transport maps to reconstruct a mouse-derived expression matrix in human cell and gene coordinates (Fig. 1D). First, the cell map transforms the data by mapping mouse cells to human cells. Next, the gene map further transforms the data by mapping mouse genes to human genes. Together, these two steps express the mouse-derived data in the coordinates of the analyzed human cells and genes.

### Hepatocyte zonation is reflected in cell- and gene-level expression patterns

We analyzed liver single-cell RNA-seq datasets from Tabula Muris Senis [14] and Tabula Sapiens [10] for mouse and human, respectively. Although these datasets contain various cell types, we focused on hepatocytes, the major parenchymal cells of the liver. Hepatocyte gene expression changes gradually with spatial position along the periportal-to-pericentral axis of the hepatic lobule, a pattern known as zonation [15, 16]. This well-characterized spatial pattern provides a biological reference for evaluating cross-species correspondences.

We selected 500 highly variable genes with known one-to-one orthologs in mouse and human, allowing us to examine whether the inferred gene correspondences recovered these known pairs. Importantly, although orthology was used to select the genes, the known ortholog pairs were not used as predefined matches when estimating either the cell or gene transport maps. For each hepatocyte, we calculated a zonation score as the mean log-normalized expression of five pericentral marker genes minus that of six periportal marker genes. Higher scores indicated a more pericentral-like expression pattern, whereas lower scores indicated a more periportal-like pattern. These scores showed structured variation across the UMAP embeddings [17] in both species (Fig. 2A, B).

**Figure 2:**
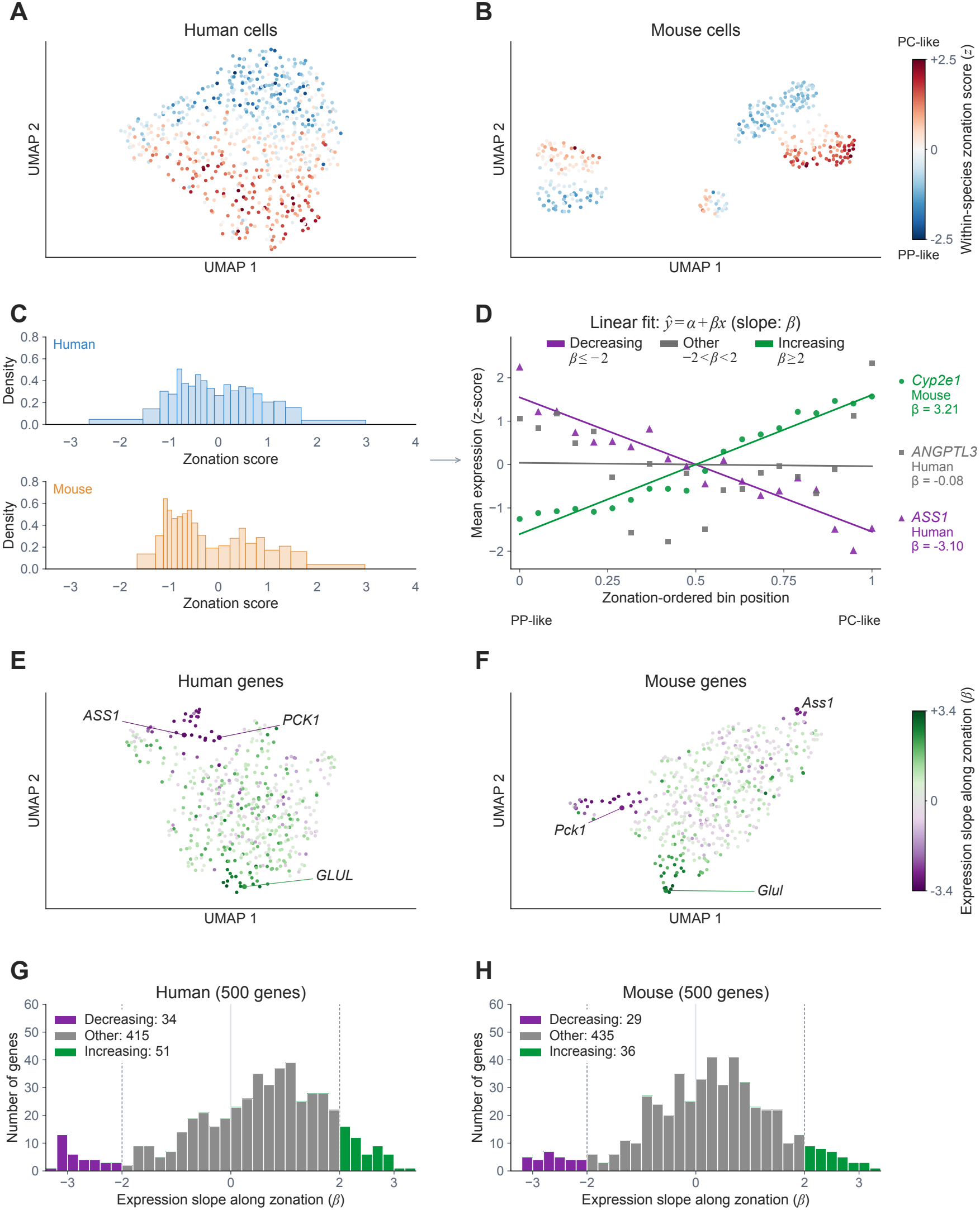
Cell- and gene-level zonation structure in mouse and human hepatocytes. (A, B) UMAP visualizations of human (A) and mouse (B) hepatocytes. Each point represents a hepatocyte and is colored by the within-species zonation score based on 11 marker genes. Blue indicates periportal-like (PP-like) states, and red indicates pericentral-like (PC-like) states. (C) Density histograms of zonation scores in human (top) and mouse (bottom) hepatocytes. Within each species, hepatocytes were ordered by zonation score and divided into 20 bins, which were also used to construct the expression profiles in (D). Bar widths indicate zonation-score intervals, and bar areas indicate the fraction of cells in each bin. (D) Representative expression profiles illustrating the slope-based classification of gene-expression trends along zonation. Points show bin-wise mean expression on a z-score scale for the bins shown in (C), and lines show linear fits against zonation-ordered bin positions scaled from 0 (PP-like) to 1 (PC-like). The fitted slope (*β*) was used to classify genes as Decreasing (*β ≤ −* 2), Other (*−*2 *< β <* 2), or Increasing (*β ≥* 2). (E, F) UMAP visualizations of human (E) and mouse (F) genes based on their expression profiles across hepatocytes. Each point represents a gene and is colored by its continuous zonation slope (*β*), from negative (purple) to positive (green). Selected zonation marker genes are labeled. (G, H) Histograms of zonation slopes for 500 human (G) and 500 mouse (H) genes. Dashed vertical lines indicate the classification thresholds at *β* = *−* 2 and *β* = 2, and colors represent the three groups defined in (D). The Decreasing, Other, and Increasing groups contained 34, 415, and 51 human genes and 29, 435, and 36 mouse genes, respectively.

We next used the zonation-based ordering to characterize gene-expression changes across hepatocytes. Within each species, cells were ordered by zonation score and divided into 20 consecutive bins from periportal-like to pericentral-like states. For each gene, mean expression within each bin was used to construct a zonation profile. A linear trend was fitted to each profile, and its slope, *β*, was used to summarize the overall direction of expression change along the zonation axis. Based on these slopes, genes were classified as Decreasing, Other, or Increasing (Fig. 2C, D).

In the gene-level UMAP embeddings, genes with negative and positive slopes tended to occupy different regions in both human and mouse, whereas genes with intermediate slopes showed broader distributions (Fig. 2E, F). The distributions of zonation slopes extended toward both negative and positive values in the two species (Fig. 2G, H). Of the 500 genes in each species, 34 human and 29 mouse genes were decreasing, 415 and 435 were classified as other, and 51 and 36 were increasing, respectively. Together, these analyses show that hepatocyte zonation is reflected at both the cell and gene levels in mouse and human liver.

### SpecLink cell-to-cell matching recovers conserved hepatocyte zonation across species

We next examined cell-to-cell correspondences between mouse and human hepatocytes. For FGW matching, we constructed within-species pairwise distance matrices for human and mouse cells, together with a cross-species feature-cost matrix based on two cell-level expression features: detected-gene fraction and normalized expression entropy (Fig. 3A, B). Using these inputs, FGW estimated a weighted transport map linking individual mouse and human hepatocytes (Fig. 3C).

**Figure 3:**
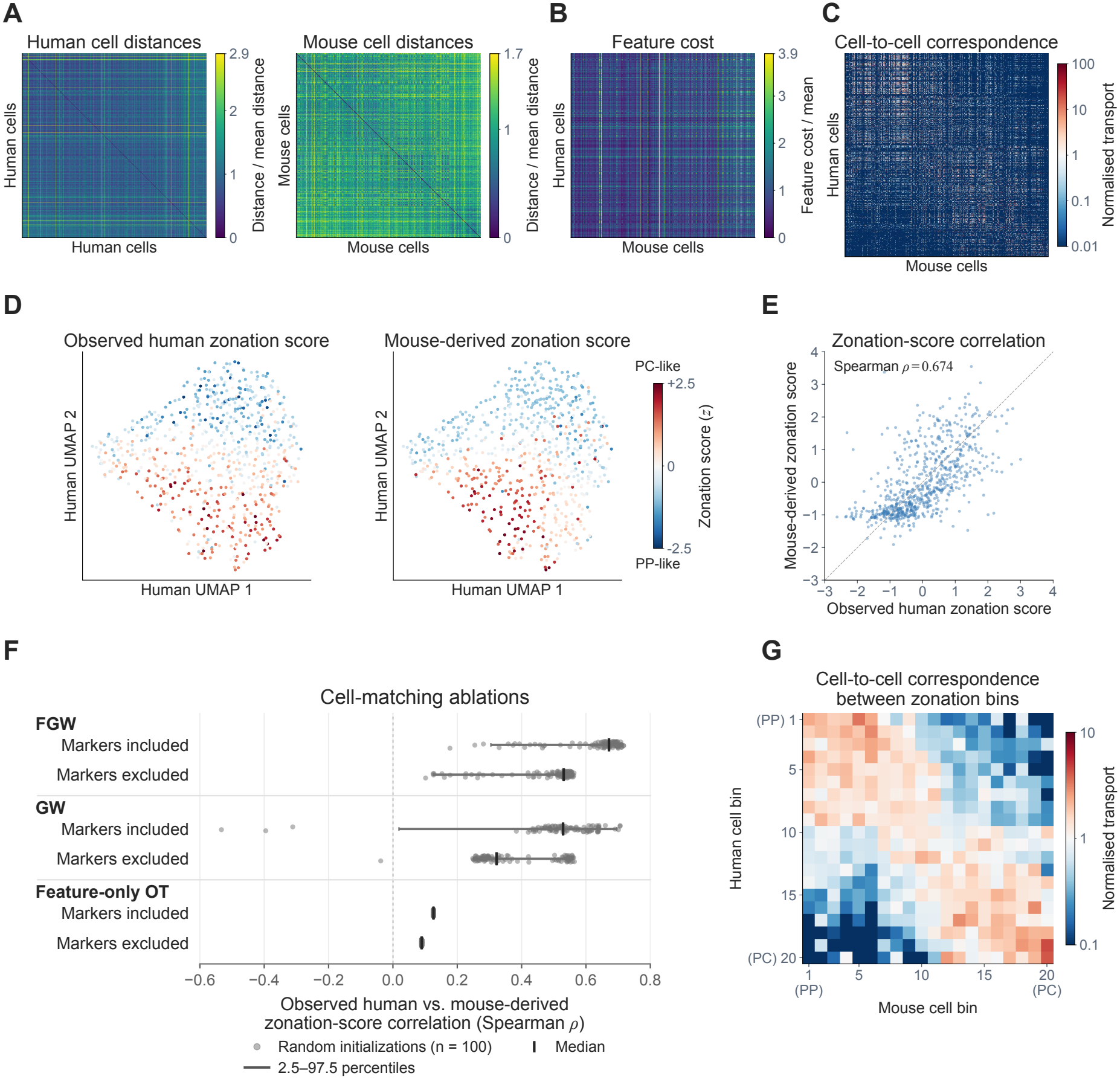
FGW-based cell correspondence captures shared hepatocyte zonation patterns across species. (A) Within-species cell-to-cell distance matrices for human and mouse hepatocytes. Cells are ordered by zonation score. Values are normalized by the mean of each matrix for visualization. (B) Cross-species feature-cost matrix used for FGW cell matching. Human and mouse cells are ordered by zonation score. Values are normalized by the matrix mean for visualization. (C) FGW-derived cell-to-cell transport matrix, with human and mouse cells ordered by zonation score. Colors indicate transport weights relative to a uniform reference on a logarithmic scale. (D) Observed human zonation scores (left) and mouse-derived zonation scores transferred through the FGW cell map (right), displayed on the same human UMAP embedding and color scale. Transferred scores were standardized across human cells for display. (E) Cell-wise correlation between observed human and transferred mouse-derived zonation scores (Spearman’s *ρ* = 0.674). The dashed diagonal line indicates identity. (F) Comparison of zonation-score correlations for FGW, GW-only, and feature-only OT, with the 11 zonation-scoring marker genes either included in or excluded from the matching inputs. Gray points show results from 100 random initializations for each condition. Horizontal lines indicate the 2.5th–97.5th percentiles across initializations, and black vertical ticks indicate the medians. Median correlations are reported in Table S2. (G) FGW transport aggregated between 20 human and mouse zonation bins, ordered from periportal (PP) to pericentral (PC). Colors indicate mean transport weights relative to a uniform reference on a logarithmic scale.

We then examined whether the inferred cell correspondences captured hepatocyte zonation across species. We compared the observed zonation scores of human hepatocytes with mouse-derived zonation scores transferred to human cells through the cell map and visualized both on the same human UMAP coordinates (Fig. 3D). The transferred scores reproduced the broad zonation-associated pattern observed in human hepatocytes, with a positive cell-wise correlation between observed and mouse-derived zonation scores (Spearman’s *ρ* = 0.674; Fig. 3E).

To assess the contributions of distance-based and feature-based information and the dependence on zonation-scoring markers, we compared FGW, GW-only, and feature-only OT, each with and without the scoring markers in the matching inputs. Sensitivity to initialization was evaluated using 100 random starts for each condition (Fig. 3F and Table S2). With the markers included, FGW achieved a higher median zonation correlation (*ρ* = 0.671) than GW-only (*ρ* = 0.529) or feature-only OT (*ρ* = 0.126). Excluding the markers reduced the median correlations for all three methods, but FGW retained the highest median correlation (*ρ* = 0.531), compared with GW-only (*ρ* = 0.322) and feature-only OT (*ρ* = 0.089). Thus, although excluding the scoring markers reduced agreement, FGW retained positive zonation correspondence without their inclusion in the matching inputs.

We further examined the distribution of transport weights across the 20 zonation bins defined in Fig. 2. The bin-level transport matrix showed enrichment near the diagonal, indicating preferential correspondence between mouse and human hepatocytes occupying similar relative positions along the zonation axis (Fig. 3G). Together, these results support the ability of FGW-based cell matching to capture shared zonation-related cell states across species.

### SpecLink links genes with similar zonation trends across species

We next examined gene-to-gene correspondences between mouse and human hepatocytes. The FGW inputs comprised within-species gene-distance matrices for human and mouse and a cross-species feature-cost matrix derived from gene-level expression summaries (Fig. 4A, B). These inputs were used to estimate a weighted gene-to-gene correspondence map (Fig. 4C). Although orthology was used to define the analyzed gene set, known ortholog pairs were not imposed as fixed assignments.

**Figure 4:**
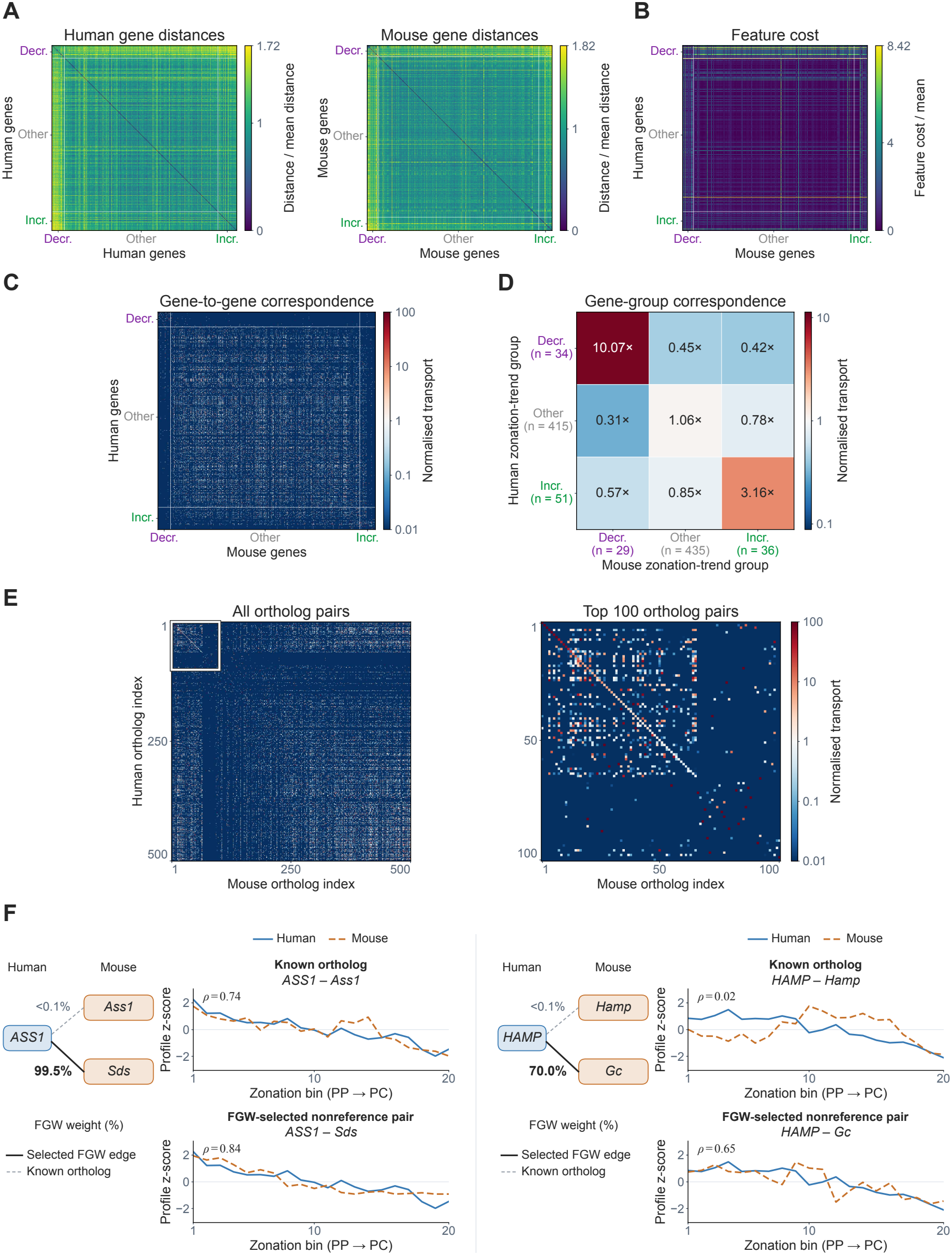
FGW gene correspondence reflects shared zonation trends across species. (A) Within-species gene-to-gene distance matrices for human and mouse hepatocytes. (B) Cross-species gene feature-cost matrix used for FGW matching. In (A) and (B), genes are ordered by the Decreasing, Other, and Increasing categories defined in Fig. 2. Values are divided by the mean of each matrix. (C) FGW-derived gene-to-gene transport matrix, with genes in the same zonation-category order as in (A) and (B). Colors indicate transport weights relative to a uniform reference on a logarithmic scale. (D) Transport enrichment between zonation-trend groups. Enrichment was calculated as the observed group-level transport proportion divided by its expected value under independence. The expected value was the product of the corresponding human and mouse group marginal proportions derived from the fitted transport matrix. A value of 1 indicates the expectation under independence, whereas values above or below 1 indicate enrichment or depletion, respectively. (E) The transport matrix in (C) reordered to place known one-to-one ortholog pairs on the diagonal. Diagonal entries represent reference ortholog pairs, whereas off-diagonal entries represent other gene pairs. The left panel shows all 500 ortholog pairs; the right panel shows the boxed subset of 100 pairs with the highest ortholog support scores. For each ortholog pair, the support score was defined as the smaller of its row- and column-standardized transport weights. Colors indicate transport weights relative to the uniform reference on a logarithmic scale. (F) Examples of high-weight correspondences outside the one-to-one ortholog reference (nonreference pairs): *ASS1* –*Sds* and *HAMP*–*Gc*. In the correspondence diagrams, solid and dashed links denote selected FGW correspondences and known ortholog relationships, respectively. Percentages indicate the fraction of each human gene’s total transport weight assigned to the indicated mouse gene. Upper plots show expression profiles for known ortholog pairs, and lower plots show profiles for the selected nonreference pairs. Observed expression was averaged across 20 bins along each species’ own zonation axis, and each resulting profile was standardized separately. Blue solid and orange dashed curves indicate human and mouse expression, respectively. Spearman’s *ρ* values were calculated between the 20-bin observed expression profiles of each human–mouse gene pair. For *ASS1*, correlations were 0.738 with *Ass1* and 0.845 with *Sds*; for *HAMP*, they were 0.021 with *Hamp* and 0.651 with *Gc*.

To evaluate whether the inferred gene correspondences reflected zonation-associated expression patterns, we aggregated transport weights between the Decreasing, Other, and Increasing gene groups defined in Fig. 2. We compared the observed group-level transport proportions with those expected under an independent correspondence preserving the fitted human and mouse transport marginals (Fig. 4D). Transport was enriched between genes with the same directional trend (10.07-fold for Decreasing-to-Decreasing and 3.16-fold for Increasing-to-Increasing), whereas correspondences between genes with opposing trends were below this independence expectation. Known ortholog relationships provided another biological reference for evaluating the inferred gene-to-gene map. Collectively, known one-to-one ortholog pairs received more transport weight than expected under uniform correspondence (0.90% observed versus 0.20% expected). When the transport matrix was reordered to place ortholog pairs along the diagonal, elevated weights were observed for a subset of these pairs (Fig. 4E). These results indicate that known reference ortholog pairs were enriched in the inferred transport map, while correspondence weights were also assigned to non-orthologous genes.

We also examined high-weight non-orthologous correspondences by comparing their observed zonation profiles with those of the corresponding ortholog pairs (Fig. 4F). For human ASS1, FGW assigned substantially more weight to mouse Sds than to its ortholog, although both showed similar decreasing zonation profiles. Both genes are involved in hepatic amino-acid metabolism, with ASS1 participating in the urea cycle and Sds in serine and threonine catabolism [18, 19]. For human HAMP, FGW similarly favored mouse Gc, whose observed zonation profile was more similar to that of human HAMP than was the profile of its mouse ortholog (Spearman’s *ρ* = 0.651 for Gc and 0.021 for Hamp). Together, these results show that SpecLink captures cross-species similarities in zonation trends beyond known ortholog relationships.

### Humanizing mouse transcriptomes through cell and gene correspondences

Having inferred cell-to-cell and gene-to-gene correspondences separately, we combined the two maps to reconstruct mouse gene-expression data in human cell and gene coordinates (Fig. 5A). As illustrated in Fig. 1D, the cell map first transfers mouse gene-expression data to human cells, yielding expression profiles of mouse genes across human cells. The gene map then converts these mouse-gene profiles into human-gene profiles, producing a reconstructed expression matrix with human genes and human cells. We refer to this computational transformation as humanization of mouse transcriptomes.

**Figure 5:**
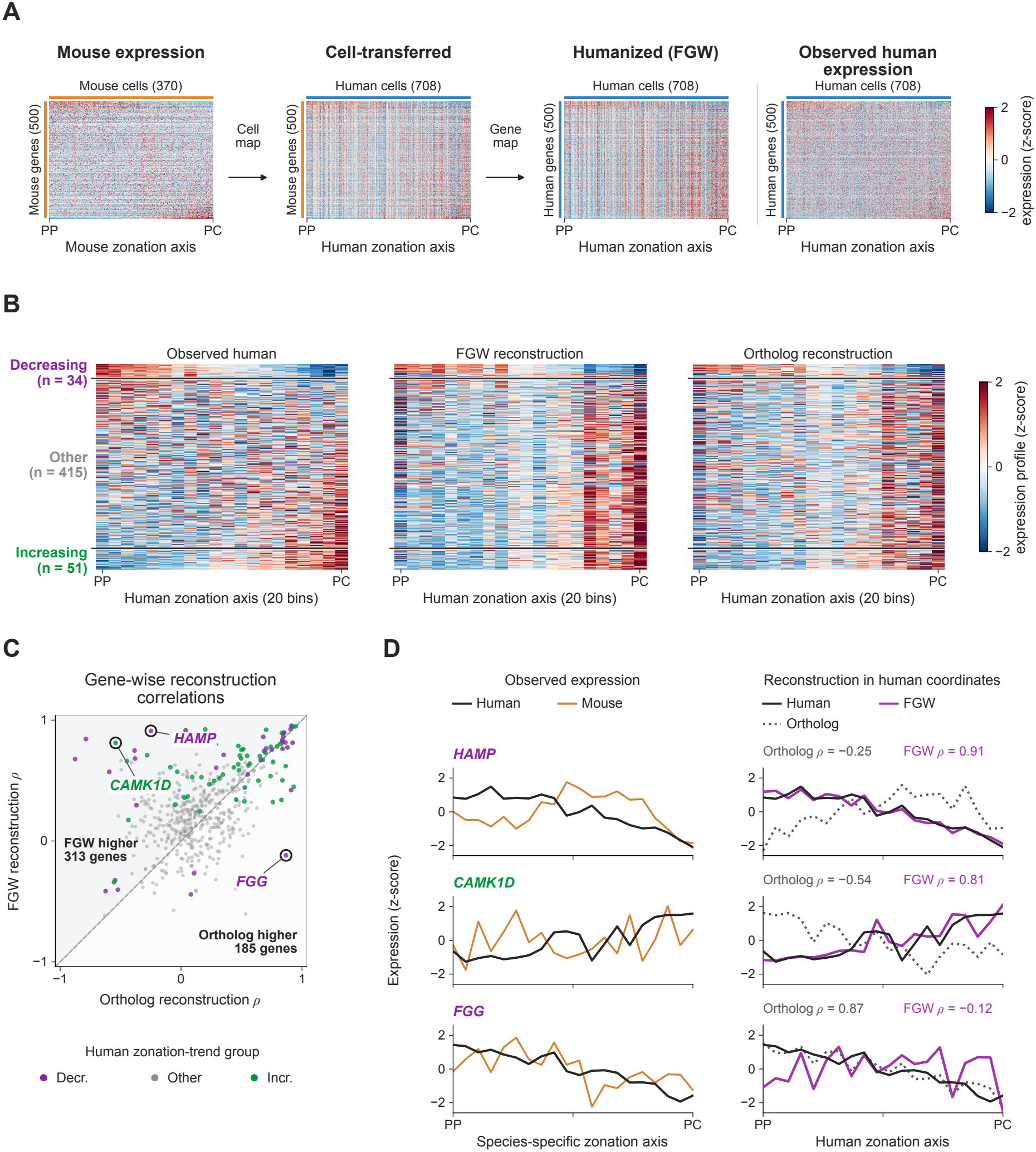
Reconstruction of human zonation profiles using cell and gene correspondences. (A) Two-step humanization of mouse expression using the cell map followed by the gene map, shown alongside observed human expression. Rows represent genes, and columns represent cells ordered by zonation score. The first two matrices share the mouse-gene order; the last two share the human-gene order used in (B). The three matrices in human cell coordinates share the same column order. Each gene was independently z-score standardized across cells within each matrix. (B) Observed human, FGW-reconstructed, and ortholog-reconstructed expression profiles averaged over the same 20 human periportal-to-pericentral (PP–PC) zonation bins. Both reconstructions use the same cell map; the gene map is either the FGW-derived map or a fixed one-to-one ortholog map. All three panels show the same 500 human genes in the same order, grouped by the observed human zonation trends defined in Fig. 2: Decreasing (*n* = 34), Other (*n* = 415), and Increasing (*n* = 51). For each gene and condition, profiles were independently z-score standardized across bins. Heatmap colors in (A) and (B) saturate at *±*2. (C) Gene-wise Spearman correlations between reconstructed and observed human zonation profiles across the 20 human bins, comparing ortholog reconstruction (horizontal axis) with FGW reconstruction (vertical axis). Each point represents a gene and is colored by its observed human zonation-trend group: Decreasing, purple; Other, gray; Increasing, green. The dashed line indicates equal correlations for the two reconstruction methods. FGW reconstruction yielded higher correlations for 313 of 500 genes (62.6%), ortholog reconstruction yielded higher correlations for 185 genes, and two genes were tied. Outlined points correspond to the genes shown in (D). (D) Examples of observed and reconstructed zonation profiles for *HAMP, CAMK1D*, and *FGG*. Left, observed human expression and the corresponding mouse ortholog expression are shown along each species’ own PP–PC zonation axis. Right, observed human, ortholog-reconstructed, and FGW-reconstructed profiles are shown on the common human zonation axis. Each curve consists of 20 bin-wise mean values and was independently z-score standardized. Reported Spearman’s *ρ* values indicate correlations with the observed human profile.

We applied this transformation to the mouse hepatocyte expression matrix and compared the resulting humanized expression matrix with the observed human data (Fig. 5A). Because zonation-associated expression patterns were difficult to discern from the individual-cell expression matrices, we grouped human cells into 20 bins according to their periportal–pericentral (PP–PC) zonation scores and averaged gene-expression values within each bin. The resulting humanized expression profiles reproduced broad human zonation patterns, including both increasing and decreasing expression trends along the PP–PC axis (Fig. 5B). Thus, the inferred cell and gene maps enabled the reconstruction of human-like zonation patterns from mouse expression data.

We next asked whether these human expression patterns could also be reconstructed using conventional ortholog correspondence. To address this, we replaced the inferred FGW gene map with a fixed one-to-one ortholog map while keeping the cell map unchanged (Fig. 5B). Although both approaches produced visually similar zonation patterns for some genes, their performance varied across genes. We quantified these differences using gene-wise Spearman correlations between reconstructed and observed human zonation profiles. FGW-based reconstruction showed higher correlations than ortholog-based reconstruction for 313 of the 500 genes (62.6%; Fig. 5C), indicating that the inferred gene map more accurately reproduced human zonation patterns for a majority of the genes examined.

To illustrate these gene-specific differences, we examined three representative genes: HAMP, CAMK1D, and FGG (Fig. 5D). HAMP has been reported to exhibit species-dependent zonation, with periportal enrichment in humans and midlobular enrichment in mice [20]. Despite these distinct zonation patterns, FGW-based reconstruction closely reproduced the decreasing human HAMP profile (*ρ* = 0.91), whereas ortholog-based reconstruction showed a negative correlation with the observed human profile (*ρ* = *−*0.25). Similarly, FGW-based reconstruction captured the increasing human CAMK1D profile (*ρ* = 0.81), whereas ortholog-based reconstruction failed to reproduce this trend (*ρ* = *−*0.54). In contrast, ortholog-based reconstruction accurately reproduced the decreasing human FGG profile (*ρ* = 0.87), while FGW-based reconstruction showed little concordance (*ρ* = *−*0.12). The successful reconstruction of HAMP and CAMK1D illustrates a key advantage of transcriptome humanization: recovering human gene-expression patterns that were not accurately reproduced by directly transferring expression from mouse orthologs.

### SpecLink links cells and genes across multiple liver cell types

Thus far, we have used hepatocyte zonation to evaluate cell-to-cell and gene-to-gene correspondences within a single cell type. We next extended the analysis to multiple liver cell types in the mouse and human datasets (Fig. 6A). Because the relative abundances of cell types differ between species, we used unbalanced fused Gromov–Wasserstein optimal transport (unbalanced FGW), which relaxes the constraints on the proportions of cells assigned across species [13, 21]. Using this approach, we inferred both cell-to-cell and gene-to-gene correspondences across the mixed cell populations.

**Figure 6:**
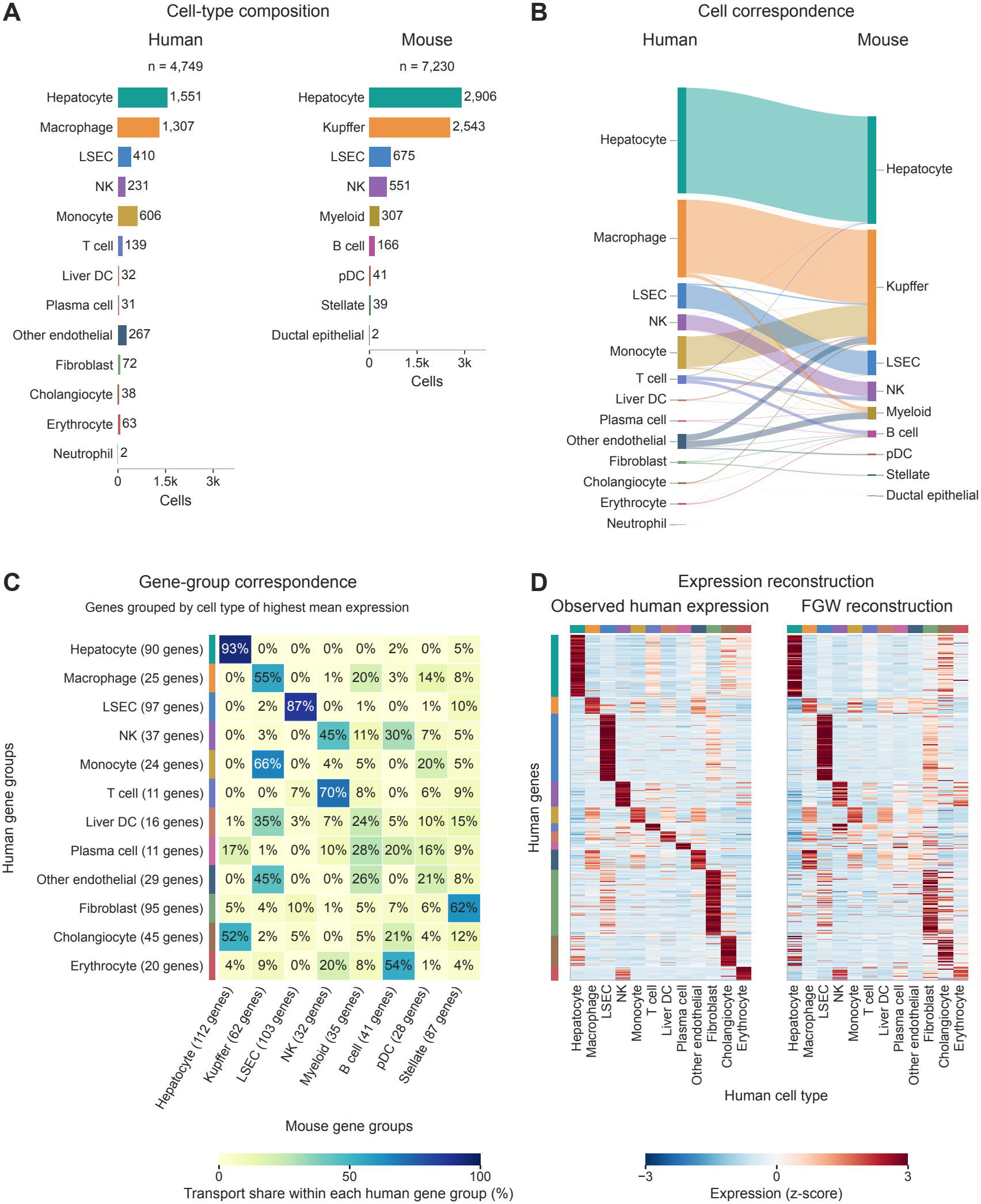
Cross-species cell and gene correspondence in mixed liver cell populations. (A) Cell-type composition of the human and mouse liver datasets. Bars indicate the number of cells assigned to each annotated cell type. (B) Cell-to-cell correspondence aggregated by annotated cell type. Ribbon widths indicate transport mass summed over cell pairs within each human–mouse cell-type combination. (C) Gene-group correspondence. Within each species, each gene was assigned to the cell type in which it had the highest mean expression. Transport weights were summed for each human–mouse gene-group pair and expressed as percentages of the total transport mass for the corresponding human gene group. Numbers in parentheses indicate the number of genes in each group. (D) Observed human and FGW-reconstructed expression averaged by human cell type and z-score standardized for each gene. Rows represent human genes, and columns represent human cell types, with the same row and column order in both heatmaps. Colored bars indicate human cell types (top) and the human gene groups defined in (C) (left). LSEC, liver sinusoidal endothelial cell; NK, natural killer cell; DC, dendritic cell; pDC, plasmacytoid dendritic cell.

To examine the cell-to-cell map, we summarized the inferred transport weights according to the annotated cell types in each species (Fig. 6B). Prominent links connected human and mouse hepatocytes and liver sinusoidal endothelial cells, while both human macrophages and monocytes were linked to mouse Kupffer cells. These results show that the inferred cell map captured correspondences across multiple liver cell populations beyond hepatocytes.

We next assessed the gene-to-gene map by assigning each gene to the cell type in which it showed the highest mean expression within each species. Transport weights were then summarized between these gene groups (Fig. 6C). The human hepatocyte and liver sinusoidal endothelial gene groups were preferentially linked to the corresponding mouse groups, while the human macrophage gene group showed the strongest correspondence with the mouse Kupffer gene group. This analysis provided a cell-type-based assessment of gene correspondence, complementing the zonation-based analysis in hepatocytes.

Finally, we combined the cell and gene maps to reconstruct expression in human cell and gene coordinates from the mouse expression matrix. Observed and reconstructed expression values were averaged by human cell type for comparison (Fig. 6D). The reconstruction retained several broad cell-type-associated expression patterns. Together, these results show that SpecLink can link cells and genes and reconstruct expression patterns in mixed liver cell populations, extending the analysis beyond the hepatocyte-focused setting.

## Discussion

In this study, we developed SpecLink to infer cell-to-cell and gene-to-gene correspondences across species and combine them for cross-species expression reconstruction. We first applied SpecLink to hepatocytes from mouse and human liver datasets. At the cell level, the inferred correspondences captured broad zonation-associated expression patterns across species. At the gene level, SpecLink linked genes with similar zonation-associated expression patterns. By combining the cell and gene maps, SpecLink enabled the computational humanization of mouse transcriptomes, reconstructing human gene-expression patterns from mouse data. We also demonstrated that SpecLink could be applied to liver datasets containing multiple cell types.

An important finding was that known ortholog pairs collectively received more transport weight than expected under uniform correspondence, even though their pairings were not provided to FGW. At the same time, SpecLink identified correspondences between non-orthologous genes (Fig. 4E, F), including pairs associated with related biological processes. These findings suggest that orthology and expression-based gene correspondence provide complementary information: orthology reflects shared evolutionary ancestry, whereas SpecLink captures similarities in gene-expression patterns that do not necessarily follow orthologous relationships. Such non-orthologous correspondences may offer opportunities to identify shared biological processes across species.

Various computational approaches have been developed to compare and transform transcriptomic data across species and biological conditions. SAMap iteratively refines cell mappings and the weights of a sequence-homology-based gene graph using expression similarity [4], whereas SATURN combines protein-language-model embeddings with gene expression to learn a shared macrogene space and cell embeddings [22]. Latent variable models provide another approach to integrating transcriptomic datasets. For example, Kanade uses a variational autoencoder to correct batch effects while preserving biological differences, including those between mouse and human cells [23]. ZENomix uses Gaussian process latent variable models to align the distributions of wild-type spatial expression profiles and mutant single-cell expression profiles in a shared latent space, enabling the reconstruction of mutant spatial transcriptomes [24]. In contrast, SpecLink explicitly estimates both cell-to-cell and gene-to-gene correspondences from gene-expression data without imposing predefined ortholog matches. The resulting cell and gene maps can then be combined to transform gene-expression data across species.

Optimal transport has been widely applied to single-cell data integration. SCOTv2 uses unbalanced Gromov–Wasserstein transport to align cell populations with different cell-type proportions [25], whereas Species-OT infers cross-species gene correspondences from transcriptomic distance structures [26]. Other approaches, such as unbalanced CO-optimal transport and SCOT+, extend optimal transport to jointly infer correspondences between cells and features [27, 28]. In contrast, SpecLink independently infers cell-to-cell and gene-to-gene correspondences using separate FGW optimizations, without imposing sequence-homology-based matches. Although gene-expression reconstruction was not directly optimized, combining the resulting maps enabled the humanization of mouse transcriptomes, reproducing human zonation-associated expression patterns. This successful reconstruction provides additional evidence that the inferred correspondences capture biologically meaningful cross-species relationships.

Applying SpecLink to other organs could further reveal which cell populations and gene-expression patterns are conserved between mice and humans and which differ across species. In particular, SpecLink may help identify cases where orthologous genes show different expression patterns across corresponding cell populations. Such comparisons could deepen our understanding of species-specific differences and provide a basis for translating findings from mouse models to human biology.

## Materials and Methods

### SpecLink model

#### Model overview

Let 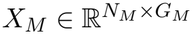 and 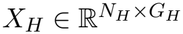 denote the log-normalized mouse and human expression matrices, respectively, with cells in rows and genes in columns. Here, *N*_*s*_ and *G*_*s*_ are the numbers of cells and genes in species *s*. SpecLink independently estimated cell-to-cell and gene-to-gene correspondences using entropy-regularized fused Gromov–Wasserstein (FGW) transport, with balanced and unbalanced settings accommodated within the same numerical framework. The resulting correspondences are then combined to enable cross-species transformation of gene-expression data, including the humanization of mouse transcriptomes demonstrated in this study.

#### Within-species distance matrices

To construct within-species distance matrices, we performed principal component analysis (PCA) separately for mouse and human expression data. For cell matching, PCA was applied to the gene-expression vectors of individual cells. For gene matching, PCA was applied to the expression vectors of individual genes across cells. In both cases, we retained the first 20 principal components and calculated pairwise Euclidean distances in the resulting PCA spaces to obtain the within-species distance matrices, *D*^*H*^ and *D*^*M*^. Each distance matrix was normalized by its mean distance to ensure comparable distance scales between species.

#### Cross-species feature costs

Human and mouse cells express different sets of genes, making direct comparison of their gene-expression profiles difficult. Instead, we represented cells using statistical features defined in the same way for both species, allowing us to calculate cross-species distances. These distances were used as feature costs in FGW matching.

For cell matching, we selected two features describing the distribution of gene expression within each cell: the fraction of detected genes and normalized expression entropy. The fraction of detected genes was defined as *K*_*i*_*/G*_full_, where *K*_*i*_ is the number of detected genes in cell *i* and *G*_full_ is the total number of genes retained after preprocessing. Normalized expression entropy was defined as

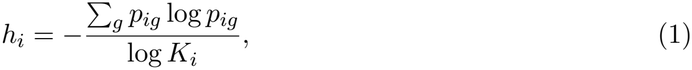

where *p*_*ig*_ is the fraction of total raw counts in cell *i* assigned to gene *g*. The entropy was defined as zero when *K*_*i*_ *≤* 1. Both features were calculated using all genes retained after preprocessing, before selecting the 500 genes for FGW matching.

For gene matching, we similarly used statistical features that could be compared between human and mouse genes. We selected three features: mean-expression-adjusted dispersion, the fraction of cells in which each gene was detected, and log1p-transformed mean raw counts. Dispersion was calculated for each gene as the variance of raw counts divided by their mean.

Because dispersion depends on mean expression level, genes were divided into up to 20 quantile-based bins according to their log1p-transformed mean expression levels. Within each bin, log1p-transformed dispersion values were standardized to z-scores. This allowed us to quantify each gene’s expression variability relative to other genes with similar mean expression levels. A similar approach to standardizing dispersion is used in Seurat’s FindVariableFeatures function (selection.method = “mean.var.plot”; [29]).

For both cell and gene matching, each feature was converted to a z-score using the mean and standard deviation calculated from the combined human and mouse data, using all retained cells for cell matching and the selected genes for gene matching. Squared Euclidean distances between the resulting feature vectors defined the cross-species feature cost matrix *C*, which was normalized by its mean value.

#### Balanced and unbalanced FGW

For both cell and gene matching, FGW estimates a transport plan Γ, which represents the correspondence between human and mouse cells or genes. Each element Γ_*ij*_ *≥* 0 describes the strength of correspondence between the *i*-th human cell or gene and the *j*-th mouse cell or gene. The transport plan is represented by a nonnegative matrix 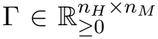, where *n*_*H*_ and *n*_*M*_ denote the numbers of human and mouse cells or genes, respectively. In balanced FGW, Γ can be interpreted as a joint probability distribution.

GW measures the discrepancy between the within-species distance structures of human and mouse cells or genes, defined as

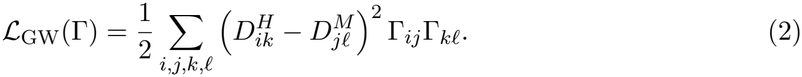

FGW combines this structural discrepancy with the cross-species feature cost *C* [13]. In balanced FGW, the transport plan is estimated by minimizing the entropy-regularized objective

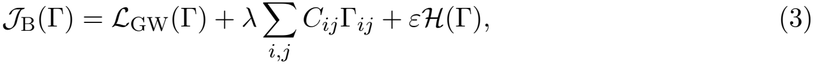

subject to

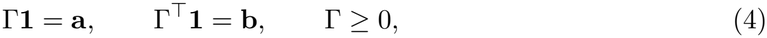

Where

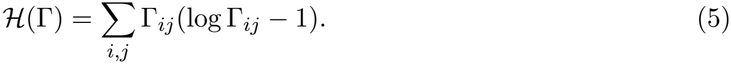

Here, *λ* controls the contribution of the feature cost, and *ε* controls entropy regularization. The vectors **a** and **b** specify the reference probability distributions of human and mouse cells or genes, respectively. In this study, we assigned uniform probabilities, *a*_*i*_ = 1*/n*_*H*_ and *b*_*j*_ = 1*/n*_*M*_. The marginal constraints ensure that the row and column sums of Γ match these reference distributions, so that its total probability equals one. Balanced FGW was used for the hepatocyte-only analyses (Figs. 2–5).

For the multiple-cell-type analysis (Fig. 6), we used unbalanced FGW to accommodate differences in cell-type proportions between species. Unlike balanced FGW, unbalanced FGW relaxes the marginal constraints, allowing Γ**1** and Γ^*T*^**1** to deviate from **a** and **b**, respectively. Consequently, the total transported mass is not constrained to one. The corresponding numerical estimation procedure is described in the following section.

#### Numerical estimation

FGW correspondences were estimated by alternating GW structural-cost updates and entropy-regularized transport solves using Sinkhorn or generalized Sinkhorn iterations for balanced and unbalanced FGW, respectively [30, 31]. At each outer iteration *n*, the GW structural cost matrix was calculated from the current transport plan as

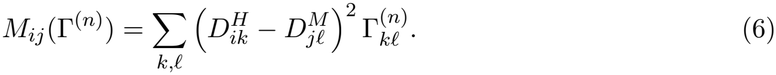

For balanced FGW, this structural cost was combined with the cross-species feature cost to obtain

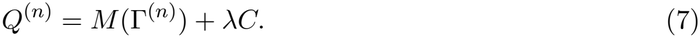

The transport plan was then updated by solving the following entropy-regularized transport problem:

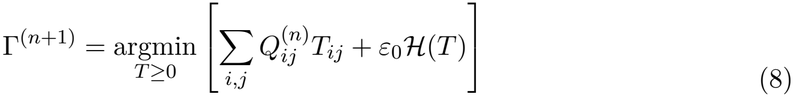

subject to *T* **1** = **a**, *T* ^*T*^**1** = **b**.

For unbalanced FGW, the marginal constraints were relaxed using generalized KL penalties. At each outer iteration, an intermediate transport plan was obtained by solving

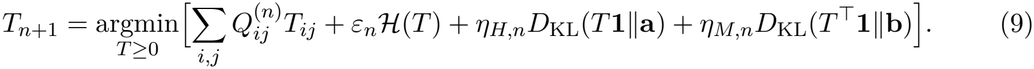

The generalized KL divergence is defined as

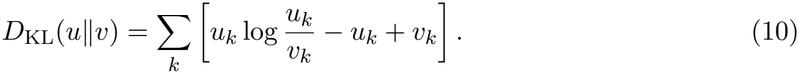

To account for changes in transported mass, the current transport matrix was rescaled at each outer iteration *n* as

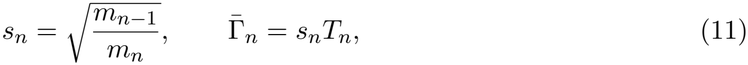

Where

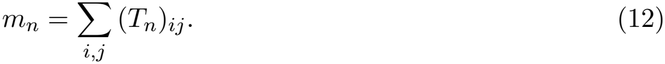

The entropy coefficient and marginal-penalty coefficients were adjusted as

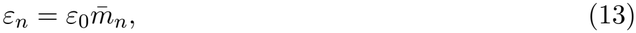

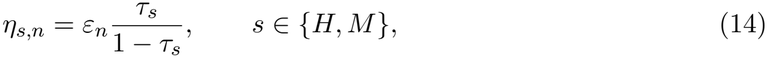

where 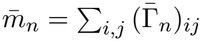 and *τ*_*s*_ controls the degree of marginal relaxation. The effective cost matrix for unbalanced FGW was then given by

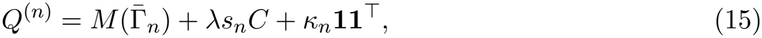

where *κ*_*n*_ is a scalar cost correction defined as

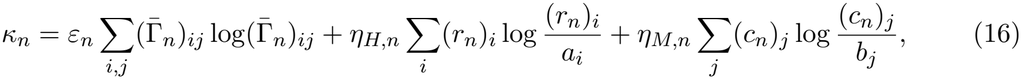

with

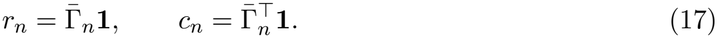

The cost matrix and regularization coefficients were held fixed during each inner Sinkhorn solve. The complete computation order, including initialization, convergence criteria, and final mass rescaling, is summarized in Algorithm S1.

Hepatocyte analyses used balanced FGW (*τ*_*H*_ = *τ*_*M*_ = 1), whereas multiple-cell-type analyses used unbalanced FGW with *τ*_*H*_ = *τ*_*M*_ = 0.95. For cell matching, we used *λ* = 0.01 and *ε*_0_ = 0.002; for gene matching, we used *λ* = 0.03 and *ε*_0_ = 0.001.

#### Cross-species transfer of zonation scores and gene-expression reconstruction

The cell and gene transport matrices, Γ^cell^ and Γ^gene^, represent joint correspondence weights between human and mouse cells or genes. To transfer zonation scores and reconstruct mouse gene expression in human coordinates, we converted these joint weights into conditional correspondence probabilities by normalizing each row. Specifically, for each human cell *i*, we calculated the probability of correspondence to mouse cell *j*, given human cell *i*. Similarly, for each human gene *g*, we calculated the probability of correspondence to mouse gene *h*, given human gene *g*:

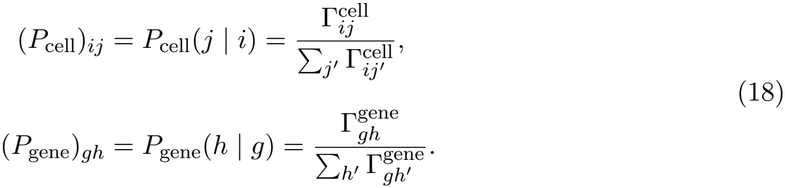

Using the inferred cell correspondence probabilities, mouse hepatocyte zonation scores were transferred to human cells as

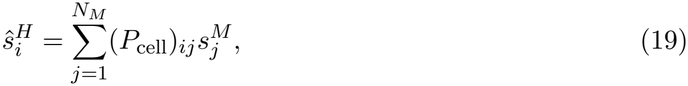

where 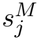 denotes the zonation score of mouse cell *j*, and 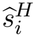 is the transferred score for human cell *i*. The transferred scores were compared with observed human zonation scores using Spearman’s rank correlation.

To reconstruct mouse gene expression in human cell and gene coordinates, we combined the cell and gene correspondence probabilities as

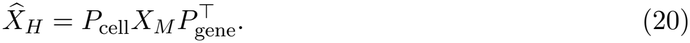

For hepatocyte reconstruction (Fig. 5), we also evaluated a baseline based on the selected reference ortholog pairs:

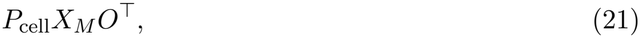

where 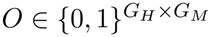 is a binary correspondence matrix with *O*_*gh*_ = 1 for selected reference ortholog pairs and zero otherwise. Both reconstructions used the same cell map and differed only in their gene maps. For both reconstructions, mean log-normalized expression was calculated within the same human zonation bins, and each gene profile was standardized across bins. Differences in Spearman correlation within 10^*−*12^ were counted as ties.

#### Datasets and preprocessing

Human and mouse liver single-cell RNA-seq data were obtained from Tabula Sapiens (Figshare version 4, https://doi.org/10.6084/m9.figshare.14267219.v4) and Tabula Muris Senis (Figshare version 3, https://doi.org/10.6084/m9.figshare.8273102.v3), respectively, using the supplied cell-type annotations [10, 14]. Human data were restricted to 10X measurements and mouse data to droplet measurements. Doublets were removed using Scanpy’s sc.pp.scrublet. Raw counts were normalized to 10,000 counts per cell and log1p-transformed. For PCA used in cell and gene matching, log-normalized expression values were z-score standardized for each gene across cells within each species. The original log-normalized values were used for expression reconstruction and zonation scoring. Human–mouse ortholog annotations were obtained from Ensembl release 110 (July 2023) using GSEApy’s BioMart interface. Ortholog correspondences were identified from the retrieved annotation tables, and reciprocal matches were examined.

#### Hepatocyte datasets and gene selection

Mouse hepatocytes were selected from 3-month-old animals, yielding 370 cells. For humans, 1,517 hepatocytes were initially selected and subjected to principal component analysis (PCA) followed by Leiden clustering. To avoid donor-related variation, cells from donor TSP6 were excluded. Among the remaining clusters, cluster 1 was retained based on quality-control metrics and hepatocyte marker expression, yielding 708 hepatocytes from donor TSP14 (Fig. S1).

For gene selection, genes with no detectable expression across the retained hepatocytes were first excluded separately for each species, leaving 23,181 human and 11,424 mouse genes. Orthologous gene pairs between humans and mice were then identified, retaining genes detected in at least 5% of cells in each species and excluding mitochondrial, ribosomal, and hemoglobin genes. This filtering yielded 5,006 ortholog pairs. The remaining genes were ranked by expression variability (standardized dispersion) within each species. Ortholog pairs were ranked by the mean of their human and mouse variability ranks, and the top 500 pairs were selected. Zonation marker genes were not specifically included in the selection.

#### Multiple-cell-type datasets and gene selection

For the multiple-cell-type analysis, separate datasets comprising 4,794 human and 7,294 mouse liver cells were prepared. Low-quality cells were excluded based on the number of detected genes and the proportion of counts contributed by highly expressed genes. Specifically, cells were excluded if they had fewer than 750 detected genes in humans or 850 in mice, if a single gene accounted for at least 70% of total counts, or if the 50 most abundant genes accounted for at least 90%. This filtering retained 4,749 human cells across 13 annotated cell types and 7,230 mouse cells across nine annotated cell types.

For gene selection, the datasets initially contained 32,328 human and 17,279 mouse genes. Highly variable genes were identified separately for each species using Scanpy’s seurat_v3 method, yielding 4,000 genes per species. Genes with low detection rates and mitochondrial or ribosomal genes were excluded. Ortholog pairs present in both gene sets were ranked by the mean of their human and mouse variability ranks, and the top 500 pairs were selected.

### Hepatocyte zonation analysis

#### Hepatocyte zonation scoring

We defined a hepatocyte zonation score using 11 genes selected based on established periportal and pericentral expression patterns [15]. For each cell *i*, the zonation score was calculated as

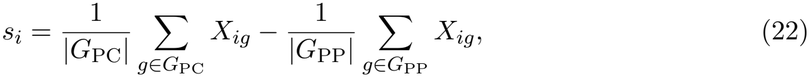

where *X*_*ig*_ denotes the log-normalized expression of gene *g* in cell *i*. The pericentral gene set *G*_PC_ consisted of GLUL, CYP2E1, CYP1A2, CYP7A1, and OAT, whereas the periportal gene set *G*_PP_ consisted of ASS1, ARG1, SDS, ALDOB, PCK1, and ALB. Corresponding mouse gene symbols were used. The marker averages used log-normalized expression before gene-wise standardization. Zonation scores were subsequently centered and divided by their population standard deviation within each species, with higher values indicating more pericentral-like expression.

#### Zonation profiles and gene classification

For each hepatocyte, a zonation score was calculated as defined above. Within each species, hepatocytes were ordered by their zonation scores and divided into 20 approximately equal-sized bins. For each gene, a zonation expression profile was defined as the mean log-normalized expression across cells in each of the 20 bins. Cells with tied scores retained their original order. For a cell of rank *r* among *N* cells, the bin index was *b* = ⌊20(*r −* 1)*/N*⌋. Each profile was then centered and divided by its population standard deviation across the 20 bins.

To classify genes according to their zonation expression patterns, linear regression was performed on each standardized profile:

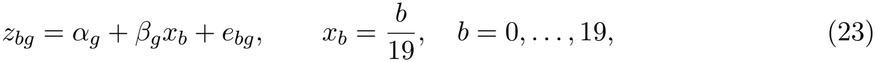

where *z*_*bg*_ denotes the standardized expression of gene *g* in bin *b*, and *β*_*g*_ represents the slope of its zonation profile. Genes were classified as Decreasing (*β*_*g*_ *≤ −*2), Other (*−*2 *< β*_*g*_ *<* 2), or Increasing (*β*_*g*_ *≥* 2). The Other category also included genes with nonlinear zonation profiles.

#### Cell-matching controls and initialization sensitivity

We compared FGW, GW-only matching, and feature-only optimal transport (OT), each with and without the 11 zonation-scoring markers in the matching inputs. GW-only matching excluded the feature-cost term, whereas feature-only OT excluded the GW structural term. For marker-excluded analyses, the scoring markers were removed from the full-gene count matrices before normalization, and the selected 500 gene pairs were reduced to 489 without replacement. We calculated within-species distances and cross-species feature costs using the marker-excluded inputs. All conditions were evaluated using the same 11-marker scores calculated before exclusion. Initialization sensitivity was assessed using 100 random starts per condition, with random initial transport plans for FGW and GW-only matching and random Sinkhorn dual potentials for feature-only OT. For the marker-excluded controls, random seeds 1–100 were used for each method. For each fitted cell map, Spearman’s correlation between observed human and transferred mouse zonation scores was calculated. Medians and empirical 2.5th–97.5th percentiles across initializations were reported (Fig. 3F). The main-analysis FGW fit used the product initialization (*T*_0_ = *ab*^*T*^) and was excluded from these summaries.

## Data availability

This study analyzed previously published, publicly available single-cell RNA-sequencing datasets of human and mouse liver from Tabula Sapiens and Tabula Muris Senis, respectively. No new sequencing data were generated in this study. Processed data generated during this study are available from the corresponding author upon reasonable request.

## Code availability

The Python (v3.9.7) code implementing SpecLink, together with the scripts used for data preprocessing, downstream analyses, and figure generation, will be made available on GitHub upon publication.

## Acknowledgments

We are grateful to Dr. Shusei Fujioka and Yunosuke Kataoka for their valuable discussions. This study was primarily supported by the Japan Science and Technology Agency (JST) through the Moonshot Research and Development Program (JPMJMS2024-9 to H.N.). Additional support was provided by JST through CREST (JPMJCR25Q2 to H.N.) and ACT-X (JPMJAX26L3 to Y.O.); by the Japan Agency for Medical Research and Development (AMED) through the Multidisciplinary Frontier Brain and Neuroscience Discoveries program (Brain/MINDS 2.0; 26wm0625322, 26wm0625210, and 26wm0625424 to H.N., and JP24wm0625416 and JP24wm0625208 to Y.Y.) and AMED-CREST (26gm2010011 to H.N. and S.S.); and by the Japan Society for the Promotion of Science (JSPS) through KAKENHI (JP25K24423 to Y.O., 26K03027 to Y.Y., and JP26K21377 to S.S.).

## Author contributions

K.N., Y.O., and H.N. conceived the project. K.N. developed the computational method and performed the computational analyses. Y.O., S.S., and Y.Y. provided expertise on single-cell omics analysis and contributed to the interpretation of the results. H.N. supervised the study. K.N. and H.N. wrote the manuscript, with input from all authors. All authors reviewed and approved the manuscript.

## Declaration of interests

The authors declare no competing interests.

## Declaration of generative AI and AI-assisted technologies in the writing process

During the preparation of this work, the authors used ChatGPT in order to receive assistance with coding and English-language manuscript preparation. After using this service, the authors reviewed and edited the content as needed and take full responsibility for the content of the publication.

## Supplementary methods

### Balanced and unbalanced FGW correspondence estimation

#### Algorithm S1

Balanced and unbalanced FGW correspondence estimation

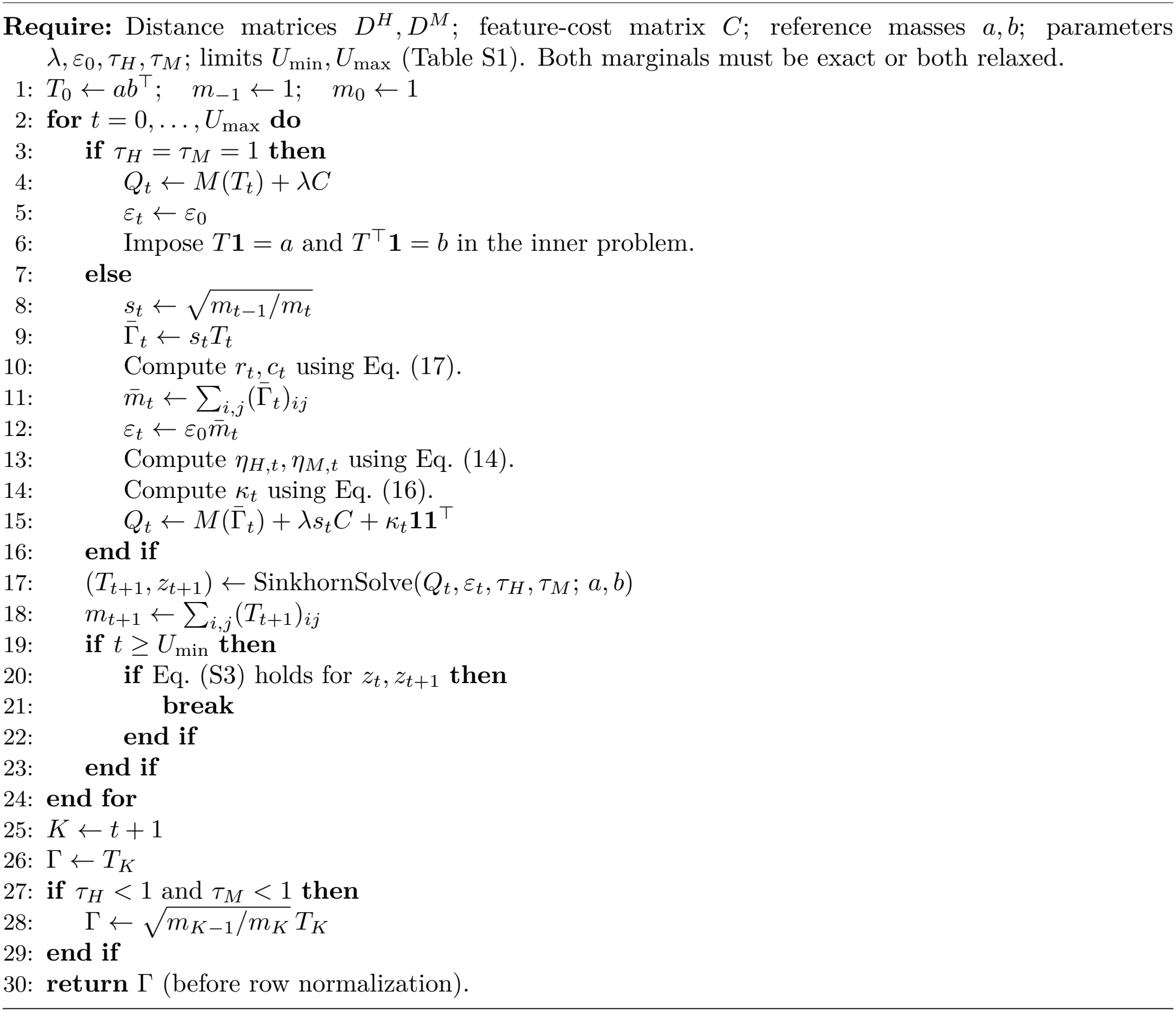

Here, `SinkhornSolve` denotes the inner solver for Eqs. (8) and (9), using dual-variable warm starts, and *z*_*t*_ is its reported regularized optimal transport cost `(reg_ot_cost)`. The initialization solve at *t* = 0 was not counted as an outer update. The returned transport plan was not row-normalized and was not required to have unit total mass.

### Numerical settings and stopping criteria

Balanced calculations used the OTT-JAX 0.5.0 [32] Sinkhorn solver in single precision. Unbalanced calculations used a double-precision NumPy solver with a stabilized kernel and Anderson acceleration with a history of five iterates. The adopted values of *λ, ε*_0_, and *τ* are provided in the main Methods.

**Table S1:** Numerical settings for the adopted fits.

| Setting | Hepatocyte cell | Hepatocyte gene | Multiple-cell-type cell and gene |
|---|---|---|---|
| Inner tolerance | 10<sup>-5</sup> | 10<sup>-2</sup> | 10<sup>-7</sup> |
| Maximum inner iterations | 10,000 | 2,000 | 20,000; 80,000 additional on retry |
| Minimum outer updates | 5 | 5 | 5 |
| Maximum outer updates | 50 | 50 | 200 |
| Outer relative tolerance | 10<sup>-3</sup> | 10<sup>-3</sup> | 10<sup>-5</sup> |

#### Inner stopping

Balanced solves used the solver’s *L*^1^ marginal-residual criterion. For unbalanced solves, the transport plan was parameterized by dual potentials *f* and *g* as

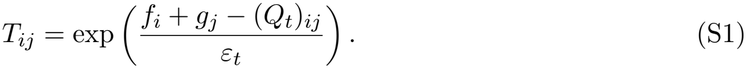

The following residual was evaluated every 10 inner iterations:

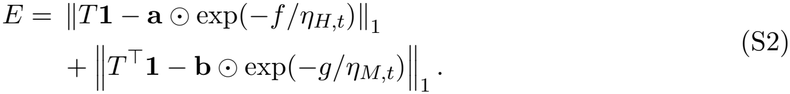

Here, ⊙ denotes elementwise multiplication. The solver stopped when *E <* 10^*−*7^. If convergence was not achieved within 20,000 iterations, the solver was resumed from the resulting dual potentials for up to 80,000 additional iterations. Failure to converge after the retry raised an error.

#### Outer stopping

Convergence of the outer iterations was assessed using successive values of the solver-reported regularized optimal transport cost, *z*_old_ and *z*_new_, with the stopping criterion

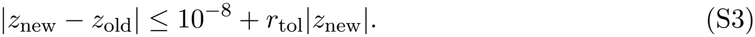

Here, *r*_tol_ is the relative tolerance specified in Table S1. The criterion was applied after at least five outer updates, excluding the initialization solve. Convergence was therefore assessed using the solver-reported cost rather than changes in the transport-matrix entries. These numerical criteria do not guarantee global optimality.

**Table S2:** Cell-matching sensitivity to initialization under the 11-marker zonation score (Fig. 3F). Each row summarizes Spearman correlations across 100 random starts. Percentiles describe variation across initializations on the same cells.

| Markers in inputs | Method | Median | 2.5th percentile | 97.5th percentile |
|---|---|---|---|---|
| Included | FGW | 0.671 | 0.304 | 0.711 |
| Included | GW-only | 0.529 | 0.019 | 0.696 |
| Included | Feature-only OT | 0.126 | 0.126 | 0.126 |
| Excluded | FGW | 0.531 | 0.127 | 0.560 |
| Excluded | GW-only | 0.322 | 0.251 | 0.559 |
| Excluded | Feature-only OT | 0.089 | 0.089 | 0.089 |

## Supplementary figures

**Figure S1:**
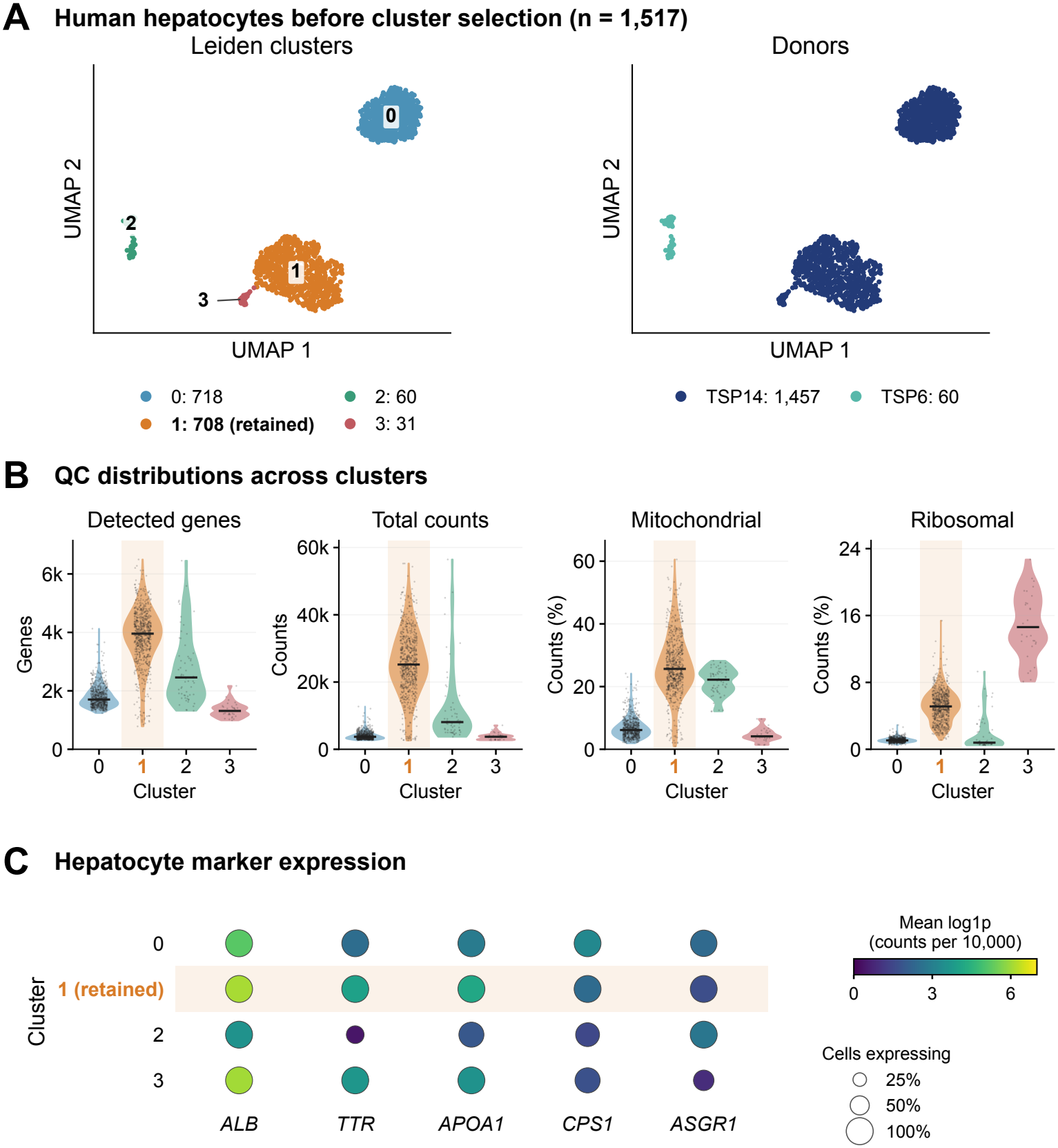
Quality-control assessment and selection of human hepatocytes. (A) UMAP visualizations of 1,517 human hepatocytes colored by Leiden cluster (left) and donor (right). Cluster 2 comprised 60 cells from donor TSP6, whereas the remaining clusters comprised cells from donor TSP14. (B) Distributions of the number of detected genes, total counts, and percentages of mitochondrial and ribosomal counts across the four clusters. Points represent individual cells, and black horizontal lines indicate medians. (C) Expression of hepatocyte marker genes across clusters. Dot colors indicate mean log1p-normalized expression (after normalization to 10,000 counts per cell), and dot sizes indicate the percentages of cells expressing each gene. Orange labels and shading highlight cluster 1 (708 cells), which was retained for subsequent analyses.

## Notes

### Competing Interest Statement

The authors have declared no competing interest.

## References

[1] K. Biharie, L. Michielsen, M. J. T. Reinders, et al. Cell type matching across species using protein embeddings and transfer learning. Bioinformatics, 39(Suppl. 1):i404–i412, 2023. doi: 10.1093/bioinformatics/btad248. URL https://doi.org/10.1093/bioinformatics/btad248.

[2] Y. Song, Z. Miao, A. Brazma, et al. Benchmarking strategies for cross-species integration of single-cell RNA sequencing data. Nature Communications, 14:6495, 2023. doi: 10.1038/s41467-023-41855-w. URL https://doi.org/10.1038/s41467-023-41855-w.

[3] R. D. Hodge, T. E. Bakken, J. A. Miller, et al. Conserved cell types with divergent features in human versus mouse cortex. Nature, 573:61–68, 2019. doi: 10.1038/s41586-019-1506-7. URL https://doi.org/10.1038/s41586-019-1506-7.

[4] A. J. Tarashansky, J. M. Musser, M. Khariton, et al. Mapping single-cell atlases throughout Metazoa unravels cell type evolution. eLife, 10:e66747, 2021. doi: 10.7554/eLife.66747. URL https://doi.org/10.7554/eLife.66747.

[5] J. Herrero, M. Muffato, K. Beal, et al. Ensembl comparative genomics resources. Database, 2016:bav096, 2016. doi: 10.1093/database/bav096. URL https://doi.org/10.1093/database/bav096.

[6] T. Hagai, X. Chen, R. J. Miragaia, et al. Gene expression variability across cells and species shapes innate immunity. Nature, 563:197–202, 2018. doi: 10.1038/s41586-018-0657-2. URL https://doi.org/10.1038/s41586-018-0657-2.

[7] M. Jung, M. Dourado, J. Maksymetz, et al. Cross-species transcriptomic atlas of dorsal root ganglia reveals species-specific programs for sensory function. Nature Communications, 14:366, 2023. doi: 10.1038/s41467-023-36014-0. URL https://doi.org/10.1038/s41467-023-36014-0.

[8] J. A. Miller, N. W. Gouwens, B. Tasic, et al. Common cell type nomenclature for the mammalian brain. eLife, 9:e59928, 2020. doi: 10.7554/eLife.59928. URL https://doi.org/10.7554/eLife.59928.

[9] Tabula Muris Consortium. Single-cell transcriptomics of 20 mouse organs creates a Tabula Muris. Nature, 562:367–372, 2018. doi: 10.1038/s41586-018-0590-4. URL https://doi.org/10.1038/s41586-018-0590-4.

[10] Tabula Sapiens Consortium. The Tabula Sapiens: A multiple-organ, single-cell transcriptomic atlas of humans. Science, 376(6594):eabl4896, 2022. doi: 10.1126/science.abl4896. URL https://doi.org/10.1126/science.abl4896.

[11] F. Mémoli. Gromov–Wasserstein Distances and the Metric Approach to Object Matching. Foundations of Computational Mathematics, 11:417–487, 2011. doi: 10.1007/s10208-011-9093-5. URL https://doi.org/10.1007/s10208-011-9093-5.

[12] P. Demetci, R. Santorella, B. Sandstede, et al. SCOT: Single-Cell Multi-Omics Alignment with Optimal Transport. Journal of Computational Biology, 29(1):3–18, 2022. doi: 10.1089/cmb.2021.0446. URL https://doi.org/10.1089/cmb.2021.0446.

[13] T. Vayer, L. Chapel, R. Flamary, et al. Optimal Transport for structured data with application on graphs. In Proceedings of Machine Learning Research, volume 97, pages 6275–6284, 2019. URL https://proceedings.mlr.press/v97/titouan19a.html.

[14] Tabula Muris Consortium. A single-cell transcriptomic atlas characterizes ageing tissues in the mouse. Nature, 583:590–595, 2020. doi: 10.1038/s41586-020-2496-1. URL https://doi.org/10.1038/s41586-020-2496-1.

[15] K. B. Halpern, R. Shenhav, O. Matcovitch-Natan, et al. Single-cell spatial reconstruction reveals global division of labour in the mammalian liver. Nature, 542:352–356, 2017. doi: 10.1038/nature21065. URL https://doi.org/10.1038/nature21065.

[16] N. Aizarani, A. Saviano, Sagar, et al. A human liver cell atlas reveals heterogeneity and epithelial progenitors. Nature, 572:199–204, 2019. doi: 10.1038/s41586-019-1373-2. URL https://doi.org/10.1038/s41586-019-1373-2.

[17] L. McInnes, J. Healy, N. Saul, et al. UMAP: Uniform Manifold Approximation and Projection. Journal of Open Source Software, 3(29):861, 2018. doi: 10.21105/joss.00861. URL https://doi.org/10.21105/joss.00861.

[18] R. J. Haines, L. C. Pendleton, and D. C. Eichler. Argininosuccinate synthase: at the center of arginine metabolism. International Journal of Biochemistry and Molecular Biology, 2(1): 8–23, 2011. URL https://pmc.ncbi.nlm.nih.gov/articles/PMC3074183/.

[19] C. Watanabe, Y. Seino, H. Miyahira, et al. Remodeling of Hepatic Metabolism and Hyperaminoacidemia in Mice Deficient in Proglucagon-Derived Peptides. Diabetes, 61(1): 74–84, 2012. doi: 10.2337/db11-0739. URL https://doi.org/10.2337/db11-0739.

[20] O. Yakubovsky, K. Bahar Halpern, S. Shir, et al. A spatial atlas of the healthy human liver from live donors. Nature, 653:1148–1157, 2026. doi: 10.1038/s41586-026-10377-y. URL https://doi.org/10.1038/s41586-026-10377-y.

[21] T. Séjourné, F.-X. Vialard, and G. Peyré. The Unbalanced Gromov Wasserstein Distance: Conic Formulation and Relaxation. In Advances in Neural Information Processing Systems, volume 34, 2021. URL https://papers.neurips.cc/paper_files/paper/2021/hash/4990974d150d0de5e6e15a1454fe6b0f-Abstract.html.

[22] Y. Rosen, M. Brbić, Y. Roohani, et al. Toward universal cell embeddings: integrating single-cell RNA-seq datasets across species with SATURN. Nature Methods, 21:1492–1500, 2024. doi: 10.1038/s41592-024-02191-z. URL https://doi.org/10.1038/s41592-024-02191-z.

[23] S. Sakaguchi, M. Tsutsumi, K. Nishi, and H. Naoki. Disentangling batch effects and biological signals across conditions in single-cell transcriptome. Patterns, 7(10):101638, 2026. doi: 10.1016/j.patter.2026.101638. URL https://doi.org/10.1016/j.patter.2026.101638.

[24] Y. Okochi, T. Matsui, S. Sakaguchi, T. Kondo, and H. Naoki. Zero-shot reconstruction of mutant spatial transcriptomes. Patterns, 7(6):101521, 2026. doi: 10.1016/j.patter.2026.101521. URL https://doi.org/10.1016/j.patter.2026.101521.

[25] P. Demetci, R. Santorella, M. Chakravarthy, et al. SCOTv2: Single-Cell Multiomic Alignment with Disproportionate Cell-Type Representation. Journal of Computational Biology, 29(11): 1213–1228, 2022. doi: 10.1089/cmb.2022.0270. URL https://doi.org/10.1089/cmb.2022.0270.

[26] Y. Tokuta, T. Nakamura, K. Fujiwara, et al. Geometric inference of cross-species transcrip-tome correspondence. Cell Reports Methods, 2026. doi: 10.1016/j.crmeth.2026.101643. URL https://doi.org/10.1016/j.crmeth.2026.101643.

[27] Q. H. Tran, H. Janati, N. Courty, et al. Unbalanced CO-optimal Transport. Proceedings of the AAAI Conference on Artificial Intelligence, 37(8):10006–10016, 2023. doi: 10.1609/aaai.v37i8.26193. URL https://doi.org/10.1609/aaai.v37i8.26193.

[28] C. Baker, T. Pham, P. Demetci, et al. SCOT+: a comprehensive software suite for single-cell alignment using optimal transport. Bioinformatics Advances, 6(1):vbaf314, 2026. doi: 10.1093/bioadv/vbaf314. URL https://doi.org/10.1093/bioadv/vbaf314.

[29] R. Satija, J. A. Farrell, D. Gennert, A. F. Schier, and A. Regev. Spatial reconstruction of single-cell gene expression data. Nature Biotechnology, 33(5):495–502, 2015. doi: 10.1038/nbt.3192. URL https://doi.org/10.1038/nbt.3192.

[30] M. Cuturi. Sinkhorn Distances: Lightspeed Computation of Optimal Transport. In Advances in Neural Information Processing Systems, volume 26, pages 2292–2300, 2013. URL https://papers.nips.cc/paper/2013/hash/af21d0c97db2e27e13572cbf59eb343d-Abstract.html.

[31] L. Chizat, G. Peyré, B. Schmitzer, et al. Scaling algorithms for unbalanced optimal transport problems. Mathematics of Computation, 87(314):2563–2609, 2018. doi: 10.1090/mcom/3303. URL https://doi.org/10.1090/mcom/3303.

[32] M. Cuturi, L. Meng-Papaxanthos, Y. Tian, et al. Optimal Transport Tools (OTT): A JAX Toolbox for all things Wasserstein, 2022. URL 10.48550/arXiv.2201.12324.

